# Rats use temporal and non-temporal cues in the MidSession Reversal task in a T-maze

**DOI:** 10.64898/2026.12.11.773279

**Authors:** Gabriel Gobbo, Fulvio R. Mendes, Marcelo S. Caetano, Armando Machado, Marcelo B. Reyes

## Abstract

In the Midsession Reversal task (MSR), animals must choose the stimulus S1 (e.g., the left lever in an operant chamber) in the first half of an experimental session and S2 (the opposite lever) in the second half, with a reversal in reward contingency at the middle of the session. Rats performing this procedure in operant chambers exhibit a near-optimal performance, whilst in a T-maze apparatus, subjects make anticipatory and perseverative errors, allegedly due to a time-based behavior. In the present study, we investigated the extent to which rats’ behavior relied on a time-based strategy when trained in the T-maze, compared to two alternative, non-temporal strategies. We trained 13 male Wistar rats, divided into two groups with different intertrial intervals (ITIs), in the MSR task with the left and right arms of a T-maze as discriminative stimuli. After asymptotic performance, test sessions were performed by halving or doubling the ITI and changing the reward contingencies to assess for time-based behavior. These manipulations displaced how rats transitioned from choosing S1 to choosing S2 in opposite ways for each group, consistent with the use of a timing strategy. This displacement, however, also evidenced the intrusion of non-temporal strategies over time-based behavior. We introduced two indices designed to investigate the mixed strategies, one for trial-counting and the other for a local cue (a win-stay/lose-shift strategy). The results suggest an interplay between timing and trial-counting. Overall, these findings reproduce the results showing that rats produce significantly more anticipation and perseveration errors in the T-maze than in operant chambers. They also show that rats display a sub-optimal performance comparable with the behavior of pigeons and starlings, and that such performance is due mainly to the use of a timing strategy. Finally, our results corroborate the MSR literature reporting that subjects may use mixed strategies to solve the task, along with recent evidence that rats are capable of showing a time-based strategy under particular experimental contingencies.

## 1. INTRODUCTION

Serial reversal learning tasks have been used to investigate how animals adapt their behavior to environmental changes (Highgate & Schenk, 2021; Shettleworth, 2010). A case in point is the Midsession Reversal task (MSR), in which the subject chooses between two options, S1 and S2, with choices of S1 rewarded only in the first half of the session, and choices of S2 are rewarded only in the second half. In Cook and Rosen (2010) seminal study, pigeons learned a matching-to-sample task during the first half of the session, and an oddity-from-sample task during the second half. At the steady state, pigeons anticipated the oddity strategy before the contingency reversal, and they persevered on the matching strategy after the contingency reversal.

The authors speculated that this suboptimal performance was a consequence of pigeons estimating the moment of reversal, timing the interval from the beginning of the session to the reversal trial. The anticipatory and perseverative errors would stem from the imprecision of the temporal estimate (). To assess the hypothesis, the authors ran test sessions in which a gap of 0, 10, and 20 min was inserted before reversal, and observed that, consistent with the temporal hypothesis, the greater the gap, the earlier pigeons changed from the matching to the oddity strategy. Several results brought further evidence of timing in the MSR task with pigeons, starlings, and rats (Machado et al., 2023; McMillan et al., 2014; McMillan & Roberts, 2012; Queiroz et al., 2026; Rayburn-Reeves et al., 2011; Rayburn-Reeves, Stagner, et al., 2013; Reyes et al., 2026; Salinas et al., 2025; Soares et al., 2023).

A number of studies with the MSR task suggest that humans, rhesus monkeys, and – under specific conditions – rats perform more accurately than pigeons, committing virtually no anticipatory and few perseverative errors (Rayburn-Reeves et al., 2011; Rayburn-Reeves, Stagner, et al., 2013; Rayburn-Reeves et al., 2017). These findings suggest that rats, monkeys, and humans use a win-stay/lose-shift (WSLS) strategy, a strategy that relies on two local cues, the choice and the outcome of the last trial: If the choice was rewarded, repeat it; otherwise, change. Used consistently, this strategy guarantees a reward on all trials except on the reversal trial.

Despite the large body of literature exploring pigeons’ behavior in the task, fewer experiments have investigated rats’ performance [see reviews in (Rayburn-Reeves & Cook, 2016; Zentall, 2020)]. Rayburn-Reeves et al. (2018) investigated whether rats’ near optimal performance in the standard MSR task was a consequence of the use of body cues to tag their last choice (e.g., standing near the chosen lever during the ITI). To reduce the impact of these cues, they used modified operant chambers with the levers on the panel opposite to the food well. The authors expected to observe behavior like the pigeons’, with anticipatory and perseverative errors. However, the modification had no effect on rats’ performance.

McMillan, Kirk, and Roberts (2014) were the first to obtain substantial numbers of anticipatory and perseverative errors in an MSR task with rats. Instead of an operant chamber, they used a T-maze apparatus, with right and left arms as the S1 and S2 choice options. With 24 trials per session, with the contingency reversing on trial 12, the rats made both types of errors, suggesting that when body cues are effectively prevented, rats adopt a different strategy, one that seems to rely on a global, error-prone cue, the time or the number of the reversal trial. Whether the rats were timing or counting was not examined.

An experimental manipulation to assess whether the timing or counting strategy is in place is to vary the intertrial interval (ITI) on probe sessions, either increasing it or decreasing it. The reason is as follows: If the subjects are estimating the reversal moment, say, t*, preferring S1 before t* and S2 after t*, then, on the probe session they would continue to reverse preference at t* but now, due to the ITI manipulation, t* would occur on a trial different from the training trial. To illustrate, if during training with a 10-s ITI, t* happens on trial 13, then with a 5-s ITI during the test session, the same t* would happen significantly later, perhaps on trial 26 if one disregards all other variables. Conversely, if during training with a 5-s ITI, t* happens on trial 13, then with a 10-s ITI in testing, the same t* would happen significantly earlier, perhaps on trial 6. On the other hand, if the rats adopted a pure counting strategy, estimating the reversal trial as n* = 13 during training, changing the ITI from training to testing would have no effect; reversal in testing would still occur around trial 13.

To generalize the foregoing reasoning, we introduce the psychometric function, P_S1_(n). The function relates the probability of choosing S1, P_S1_, to trial number, n. At the steady state, the function typically starts near 1 (exclusive preference for S1) during the first trials and ends near 0 (exclusive preference for S2) during the last trials. The trial n* in which the function crosses indifference (i.e., P_S1_(n*) = 0.5) defines the Point of Subjective Equality (PSE); at the steady state, n* tends to be close to the reversal trial. We may also say the function is centered or located at trial n*. Whether and how the psychometric function changes when the ITI is manipulated during testing depends on whether the rats’ strategy is time– or number-based. If the latter, the function should not change its location. If the former, the function should shift, to the left if the ITI increased, or to the right if the ITI decreased (e.g., Machado et al., 2023; McMillan & Roberts, 2012; Reyes et al., 2026).

In the current study we replicated and extended the third experiment in McMillan, Kirk and Roberts’ (2014) study, in which rats performed the MSR task in a T-maze. We extended the experiment by manipulating the ITI on probe sessions. Our objective was to examine whether rats use a timing strategy to solve the MSR task in a T-maze. Furthermore, we attempted to quantify the extent to which the timing cue guided the rats’ behavior by means of the relative shifts of the psychometric curves from training to test sessions. By comparing the observed shifts based on pure timing, pure counting, and pure reward-following (WSLS), we intended to unravel the multiple sources of stimulus control in the T-maze based MSR task.

## 2. METHODS

### 2.1. Subjects

Fourteen male Wistar rats (*Rattus norvegicus*) participated in the study. They were obtained from the Institute for Pharmacology and Molecular Biology at the Federal University of São Paulo (São Paulo, Brazil) when they were 12 months old. They were housed in polystyrene cages with 2 or 3 animals per cage with free access to water in a colony room with a 12h/12h light/dark cycle, light cycle beginning at 7 am. The rats were maintained in accordance with a protocol approved by the Animal Care and Use Committee at the Federal University of ABC (protocol number 2358161122).

All rats had previously trained in a similar MSR task in operant chambers, but they had no experience with mazes. Experimental sessions took place around 1 pm every day. Throughout the experiment, the animals were maintained at 85% of their *ad-libitum* weight.

### 2.2. Apparatus

The experiment was conducted in a plus-maze made of MDF wood (coated with a black finish). One of the arms was blocked with a white obstacle, 13 cm wide and 23 cm height – large enough for making it impossible to transpose – to transform the apparatus into a T-maze. Each arm was 61.5 cm long and 10 cm wide, the choice point was 10 x 10 cm, the choice arms were placed on either side of the choice point and perpendicular to the start arm. Two barriers, 13 cm wide and 20 cm height, constructed from the same material as the T-maze, could be inserted to block the path on the start arm (Block 1 in Figure 1A) and the choice arms (Block 2). At the end of each choice arm, a white PVC cup attached to the outside wall was used to deliver the food. The maze was placed 1 m above the floor and at the center of a 2.5 × 2.5 m room that contained an overhead light (lit during the whole session), a door, and a table as extra maze cues. The maze arms were cleaned with a 70% alcohol solution after each individual training session.

**Figure 1.**
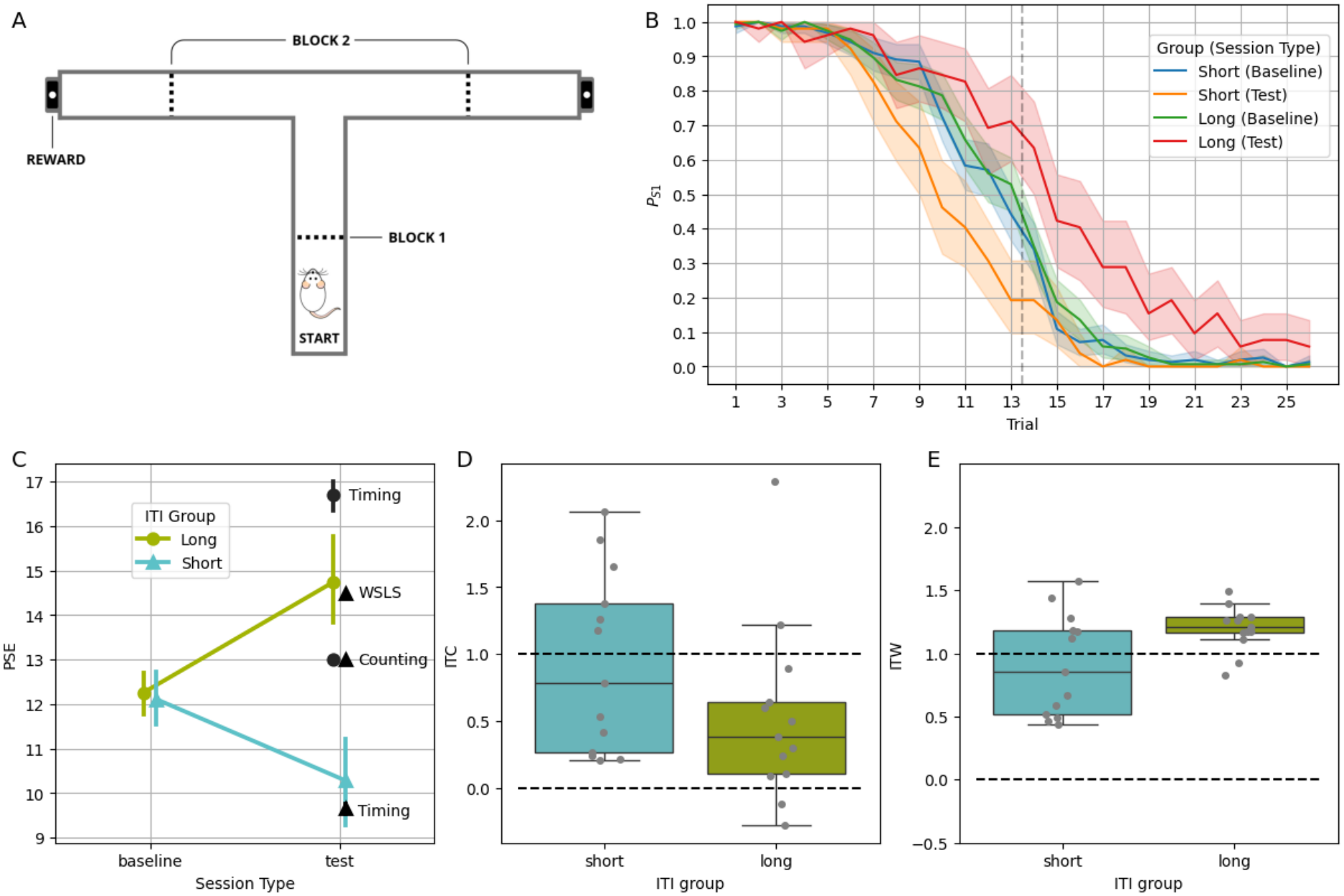
(A) Illustration of the T-maze. (B) Proportion of choices of the first correct stimulus (*P*_S1_) averaged across rats for each experimental group as a function of trial number on baseline and test sessions. Shaded areas represent 95% CI of the mean. (C) Point of Subjective Equality (PSE) averaged across rats from each group (Short or Long) as a function of session condition (baseline or test). Tests results for Short and Long groups (blue triangles and green circles, respectively) compared with the expected PSE for alternative strategies (black triangles and circles). Error bars represent the bootstrapped 95% CI of the mean. PSE for a WSLS strategy for group Long omitted, as it is expected to occur at the end of the session, i. e., after trial 26. (D) and (E), boxplots with the values of ITC and ITW, respectively, for both Short and Long ITI groups, each point represents the mean data from one rat.

### 2.3. Procedure

#### Pre-training

Rats participated in 10 experimental sessions conducted once a day. Each session lasted a maximum of 10 minutes or until the rat completed 26 trials. Each trial began with the rat placed at the start chamber. The experimenter lifted the first barrier (Block 1 in Figure 1A) to allow the rat to explore the maze. When the rat moved through the initial arm, the experimenter inserted the barrier to prevent the animal from returning to the start chamber. After the rat reached the end of a choice arm, the second barrier (Block 2) was inserted to prevent it from returning to the choice point. At the end of the choice arm, the rat had access to the food cup that could be baited with a sucrose pellet. The next trial began once the rat was placed back at the start chamber by the experimenter. The experimenter did not intervene if a rat did not complete a trial (either by remaining in the start chamber or by stopping before entering a choice arm). For seven rats, the right food cup (S1) contained a sucrose pellet during the first 13 trials (S1+/S2-) and the left food cup (S2) contained a pellet for the last 13 trials (S1-/S2+). For the other rats, the left-right, S1-S2 mapping was applied. All these procedural details remained in effect throughout the experiment.

#### Phase 1

All rats experience, in total, 46 training sessions and 4 testing sessions. Test sessions were performed after asymptotic performance, between two consecutive test sessions, rats experienced 5 training sessions. In both types of session, trials were separated by an intertrial interval (ITI), controlled by the experimenter with a stopwatch. Seven subjects trained with 5-s ITI (Short group) and the other seven rats trained with 10-s ITI (Long group), with the left-right, S1-S2 mappings represented in each group. Training sessions lasted approximately 6 min for Short group and 8 min for Long group. One rat from the Short group (S1-S2: right-left) became ill and was removed from the experiment. Once rats have reached an asymptotic performance (after 32 training sessions), test sessions were applied. In the test sessions, the rats from the Short group were tested with a 10-s ITI, whereas the rats from the Long group were tested with a 5-s ITI. Between two consecutive test sessions, rats experienced 5 training sessions.

Table 1 shows the contingencies of reinforcement on train and test sessions of phases 1 and 2. During training, the standard MSR contingencies for both groups were in effect: S1 was rewarded from trial 1 to 13, and S2 from trial 14 to 26. During testing, the contingencies differed between groups. In the Short group, choices of S1 were still rewarded on trials 1 to 13, but choices of S2 were rewarded on trials 7 to 26. In the Long group, choices of S1 were rewarded on all trials and choices of S2 were rewarded on trials 14 to 26. The reinforcement contingencies during testing attempted to reduce the generalization decrement that otherwise would take place if the training contingencies remained in effect during testing (see Soares et al., 2022, and Machado et al., 2024, for a detailed argument).

**Table 1.** Experimental contingencies and ITI durations on training and test sessions.

|  | **Short group** |  | **Long group** |  |
|  | **Train** | **Test** | **Train** | **Test** |
|---|---|---|---|---|
| **ITI** | 5 s | 10 s | 10 s | 5 s |
| **S1+** | 1-13 | 1-13 | 1-13 | 1–26 |
| **S2+** | 14-26 | 7-26 | 14-26 | 14-26 |

#### Phase 2

This phase comprised 36 training sessions and 4 test sessions. Test sessions were performed after asymptotic performance (after 21 retraining sessions), between two consecutive test sessions, rats experienced 5 training sessions. The subjects were retrained with the alternative ITI trained in Phase 1, that is, rats in the former Short group (5-s ITI) were retrained with the 10-s ITI and vice versa. The test sessions followed the same rationale of Phase 1, with rats tested with a distinct ITI and reward contingency from training.

### 2.4. Data Analysis

To assess differences between training and testing, for each phase we took the 3 training sessions preceding each test as a baseline, averaged the 12 baselines and the 4 test sessions of each rat separately and obtained two psychometric functions, one characterizing the training and the other the testing. We also performed logistic regression on each rat training and testing session using trial number as the independent variable and *P*_S1_ (1 for S1 choices, 0 for S2 choices) as the dependent variable. The obtained PSEs were then averaged separately across training and testing for each rat in each phase. Four data points from four different animals could not be included in the analyses. For two animals, data from two baseline sessions (one session per rat) could not be fitted to the logistic model, as their behavioral performance did not allow for a reliable fit. For the other two animals, two test sessions (one session per rat) could not be fitted because the animals did not complete the sessions. Therefore, these data points were treated as missing in the respective analyses.

Because a preliminary analysis showed no effect of Phase on the testing PSEs, we combined the data from the two phases (for Short group *M* = 10.9, *SE* = 4.46 for Phase 1 and *M* = 9.72, *SE* = 3.67, for Phase 2; *t*(11) = 1.21, *p* = .252; for Long group *M* = 14.3, *SE* = 5.4 and *M* = 15.4, *SE* = 6.27, respectively; *t*(10.99) = –0.72, *p* = .485). All subsequent group analyses relied on 13 data points, one per rat.

To assess whether performance during the test sessions reflected a mixed strategy, we calculated two indices to compare the observed PSE with the PSEs predicted by a purely temporal strategy and by two alternative, non-temporal strategies. The Index of Timing versus Counting (ITC) compared temporal control with a strategy based on counting the number of trials until reversal, whereas the Index of Timing versus Win–Stay/Lose–Shift (ITW) compared temporal control with a WSLS strategy. The indices were calculated as follows:

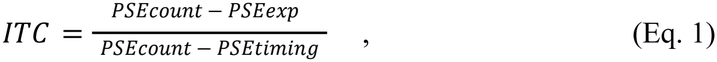

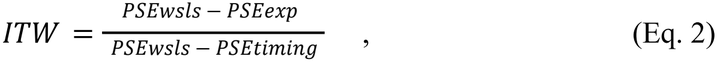

where PSE_count_ represents the trial in which animals would revert their choices if they used a pure counting strategy, PSE_timing_ if they used a pure timing strategy, PSE_wsls_ if they used a pure WSLS strategy, and PSE_exp_ the actual reversal trial in the test session. For both ITC and ITW, values closer to 1 indicate a timing strategy, and values closer to 0 indicate the use of a non-temporal strategy (counting or WSLS). To estimate these indices, we set PSE_count_ to 13, the reversal trial experienced in all training sessions of each group. As for PSE_wsls_, for the Short group we set it to 14, the trial S1 ceased to be reinforced in test sessions, and for the Long group we set it to 27 because S1 was rewarded on all 26 trials in the test sessions. Finally, PSE_timing_ was estimated taking the average reversal time on baseline divided by the average trial duration on test sessions, calculated for each rat and test independently. The result yielded for each rat the predicted trial on which behavior should reverse in the test session if the rat adopted a pure timing strategy.

Statistical analyses were performed with Wilcoxon signed-rank tests to compare the experimental data between groups and with predicted results for different strategies. When applicable, Common Language Effect Size (CLES) and Rank-Bisserial Correlation (r_rb_) were used as effect size measures. All data analyses were performed in Python with Pingouin library (Vallat, 2018) for statistical tests.

## 3. RESULTS

Figure 1B shows the average performance of each group on baseline and test sessions. On baseline, both groups showed a strong preference for S1 at the beginning of the session, and for S2 at the end of the session. All animals made significant anticipatory, pre-reversal errors, and perseverative, post-reversal errors. Preference changed from S1 to S2 around trial 12 (*SE* = 0.6, for both groups). During the test session, the functions shifted as the time-based strategy predicted. When the ITI decreased (Long group), preference reversed later than in training, around trial 15 (*SE* = 1.0). The rats persevered more on S1 than before. In contrast, when the ITI decreased (Short group), preference reversed earlier than in training, around trial 10 (*SE* = 0.84). The rats made more anticipatory choices of S2 than before.

Figure 1C shows the mean experimental PSE, as a function of condition, compared with the expected PSEs based on: (i) a pure timing strategy; (ii) a win-stay/lose-shift strategy; and (iii) a counting strategy. If rats were just counting trials to choose when to switch to S2, the PSE for both groups would be around the same trial in both training and testing sessions. This was clearly not the case, as the groups changed in different directions in test sessions, with Short group showing a smaller PSE and Long group a larger PSE, compared to its respective baseline. A Wilcoxon signed-rank test showed a significant difference between groups on test sessions, with a higher PSE for Long group (*Mdn* = 14.5) compared to the Short group (*Mdn* = 10.5), *W* = 0, *p* < .001, CLES = 0.98.

If the direction of the shifts in the PSE is consistent with timing, the magnitudes of the shifts, particularly for the Long group (Figure 1C, circles), also reveal that no pure strategy accounts for the effect, and it seems that cues other than timing also played a role. Figure 1D presents boxplots with the mean ITC values for both experimental groups. The median value was higher in the Short group and closer to 1 (*Mdn* = 0.78, IQR = 1.10) than in the Long group (*Mdn* = 0.38, IQR = 0.53). Two Wilcoxon signed-rank tests showed that the ITC values were different from zero for both the Short group (*W* = 0, *p* < .001, *r_rb_* = 1.0) and the Long group (*W* = 8, *p* < .001, *r_rb_* = .82), this may indicate that the behavior of animals in the Long group is predominantly guided by a combination of a timing and a trial-counting strategy. Similarly, Figure 1E shows the boxplots with the mean ITW values, the indices for both groups were closer to 1 (*Mdn* = 0.85, IQR = 0.66, for Short group; *Mdn* = 1.2, IQR = 0.12, for Long group). Two additional Wilcoxon signed-rank tests showed that the ITW values were different from zero (*W*s = 0, *p*s < .001, *r_rb_* = 1.0). These results suggest that rats show clear evidence of a time-based behavior compared to a WSLS strategy.

To assess whether experimental groups shared a common strategy, we compared the ITC values and ITW values between groups. The analysis revealed a significant difference in ITW between groups (*W* = 14, *p* = .02, CLES = 0.71), with animals in the Long group showing higher index values, whereas no difference was detected between groups for ITC values (*W* = 32, *p* = .37). Taken together, these results suggest that rats mixed timing and trial-counting strategies to estimate the reversal trial during test sessions. Additionally, ITC showed greater variability than ITW for both experimental groups (Figures 1D and 1E). One possible explanation is that ITC is more sensitive compared to ITW, as minor changes in animals’ mean PSE during test sessions can produce significant deviations in ITC results. The higher sensitivity in ITC may result from the parameters used to calculate its denominator being closer in magnitude than those used in ITW (see Equations 1 and 2). As a consequence, variations in the numerator, which is subject to experimental variability, produce greater variations in the index.

This observation does not affect the general conclusion regarding the strategies the rats use: even outliers in the ITC, still behave much more like a mixed strategy between counting and timing than like a WSLS strategy. For example, we can highlight the performance from the rat in the Long group with the highest ITC value (Figure 1D, ITC ≃ 2.5). Such a high value shows that, on average, this animal shifts choice beyond the trial expected for a time-based strategy (and much beyond the counting strategy), suggesting that a WSLS might be in place. However, the ITW for this animal is close to 1 (Figure 1E, ITW ≃ 0.8), suggesting that the animal is far from using a WSLS strategy (ITW = 0). Hence, even the rat with the extreme ITC value is clearly far from using a pure WSLS strategy, supporting the idea that the extreme value might result from variability rather than from a different strategy.

## 4. DISCUSSION

Using an MSR task in a T-maze, we reproduced the basic findings first reported by McMillan *et al*. (2014): Rats make more anticipatory and perseverative errors in the T-maze than in the standard operant chambers. What accounts for these errors remains unclear, though. Several studies showed that poor performance in the MSR stemmed from the use of temporal cues. Having learned the time of the contingency reversal, animals use the time into the session to decide which option to choose, S1 before the reversal, and S2 after the reversal (Cook et al., 2021; Cook & Rosen, 2010; Machado et al., 2023; McMillan et al., 2014; McMillan & Roberts, 2012; Nosofsky et al., 2024; Rayburn-Reeves, Laude, et al., 2013; Rayburn-Reeves, Stagner, et al., 2013; Salinas et al., 2025; Santos et al., 2019, 2021; Soares et al., 2023). Because timing is imprecise, errors occur.

However, without explicit tests, we cannot exclude the use of number cues: Having learned the number of the contingency reversal trial, rats could use trial number to decide which option to choose, S1 before the reversal trial, and S2 after the reversal trial. Because counting is imprecise, anticipatory and perseveration errors are expected. To distinguish between the time– and number-based processes, one needs a test that reveals which of the two cues is used. In the present study, the test consists in changing the ITI from training to testing. By comparing the performance during baseline training and probe test sessions, we found that when the ITI was doubled, the rats reverted their preference on an earlier trial – the PSE decreased compared to baseline; and when the ITI was halved, the rats reverted their preference on a later trial; the PSE increased. These results strongly support the hypothesis that rats use mainly the time elapsed from the beginning of the session to guide their decisions about which arm to choose.

However, the magnitudes of the change in the PSE between training and testing were not fully explained by the timing strategy. In fact, on the average, they fell short of the predicted changes, with the average resting in between the value predicted by pure timing and the value predicted by pure counting or pure reward-following (Figure 1C). During training sessions, and regardless of ITI, the rats shifted preference from S1 to S2 around trial 12. When the ITI increased, the shift occurred around trial 10 on average rather than on trial 9 as predicted by the timing hypothesis. The discrepancy between expected and observed results might be explained by the rats relying also on one or two other cues, (i) the number of trials to the reversal, which would predict 13, or (ii) the non-reinforcement of S1, which would predict 14. In either case, the observed result would be due to a mixed strategy. Similarly, when the ITI decreased, the shift occurred around trial 15 on average, rather than on trial 17 as predicted by timing. The difference could be attributed to a trial-counting strategy, which would predict 13; it is less likely to involve a reward-following strategy, which would predict a reversal only after the end of the session. Overall, our findings are consistent with a mixture of temporal and numerical control. Similar results have been observed with pigeons (Santos et al., 2021) and starlings (Salinas et al., 2025). The results from both indices, ITC and ITW, also suggest a strategy involving temporal and numerical cues. Specifically, the ITW index, which assesses a timing-WSLS strategy, showed values close to 1, indicating a predominantly time-based behavior. In contrast, the ITC index revealed a slight tendency for the rats to count the number of trials during certain test sessions, regardless of the ITI group.

Reyes et al. (2026) exposed rats to an MSR task in a standard two-lever operant chamber. The protocol was like the one used in the present study – train with an ITI and then test with a different ITI. Their results suggested that rats also used a mixed strategy involving temporal and non-temporal cues. Curiously, the non-temporal cue was not trial number but response outcome. That is, in the present study we see timing influenced by trial-counting whereas in the former study we see timing influenced by the outcome of the previous trial (WSLS strategy).

Since local cues provide more accurate information, it is not surprising that rats perform much better in the operant conditioning boxes than in the T-maze. Particularly, the results shown here give further empirical confidence to the hypothesis that the best performance of rats in operant chambers are due to the possibility that they retain the choice previously made with postural or body-orientation strategies that, in turn, reduce the working memory load (McMillan et al., 2014; Rayburn-Reeves et al., 2018). They also support the idea that the reliance on timing emerges from difficulties retaining in memory the local cues (e.g., the choice made on the last trial and its outcome). As a result, subjects are forced to rely on global cues, such as estimating the time or the number to the reversal trial.

To summarize, we built upon McMillan *et al*. (2014) experiment by training rats in the MSR task using a T-maze, and by directly testing the timing hypothesis by manipulating the ITI during test sessions. The results provide evidence that rats employed mainly a time-based, although mixed with a trial-counting strategy, to perform the task. Future research may explore the potential influence of handling during the task, which might facilitate counting by making each trial more distinctive, perhaps using an automatic version of the T-maze (e.g., 8-shaped maze). Moreover, if the suboptimal performance observed in the current study was due to the absence of corporal cues, then rats should exhibit similar results when trained without these cues in operant chambers as well.

## 5. ACKNOWLEDGMENTS

We would like to thank the Timing and Cognition Lab at UFABC for useful discussions and feedback, and Lohan Silva Risério for support in data collection.

## 6. AUTHOR CONTRIBUTIONS

Gabriel Gobbo: Conceptualization, Methodology, Software, Formal Analysis, Investigation, Data curation, Writing – Original Draft, Writing – Review and Editing, Visualization. Fúlvio R. Mendes: Methodology. Marcelo S. Caetano: Conceptualization, Writing – Review and Editing. Armando Machado: Conceptualization, Writing – Review and Editing. Marcelo Reyes: Conceptualization, Methodology, Software, Validation, Formal Analysis, Resources, Writing – Original Draft, Writing – Review and Editing, Supervision, Project administration, Funding acquisition.

## 7. DECLARATION OF INTEREST

The authors declare that they have no known competing financial interests or personal relationships that could have appeared to influence the work reported in this paper.

## 8. FUNDING

This work was supported by grants from Fundação de Amparo à Pesquisa do Estado de São Paulo (Grant 2022/16315-0) and Conselho Nacional de Desenvolvimento Científico e Tecnológico (INCT NeuroComp 408389/2024-9) to Marcelo Reyes. Armando Machado was supported by the Portuguese Fundação para a Ciência e Tecnologia (FCT 2022.04861.PTDC and UIDB/04810/2020). Marcelo Caetano and Armando Machado were supported by the Brazilian Instituto Nacional de Ciência e Tecnologia sobre Comportamento, Cognição e Ensino (FAPESP Grant 2026/01540-9; and CNPq Grant 409051/2024-1) and by FAPESP (Grant 2022/00312-1).

## 9. DATA AVAILABILITY

All data will be available upon request.

## 10. DECLARATION OF GENERATIVE AI IN THE MANUSCRIPT PREPARATION

During the preparation of this work, the authors used GPT-6 exclusively to improve readability and clarity on parts of the text already written by the authors. After using this tool/service, the authors reviewed and edited the content as needed and takes full responsibility for the content published.

## Supplementary Material

**Supplementary figure 1.**
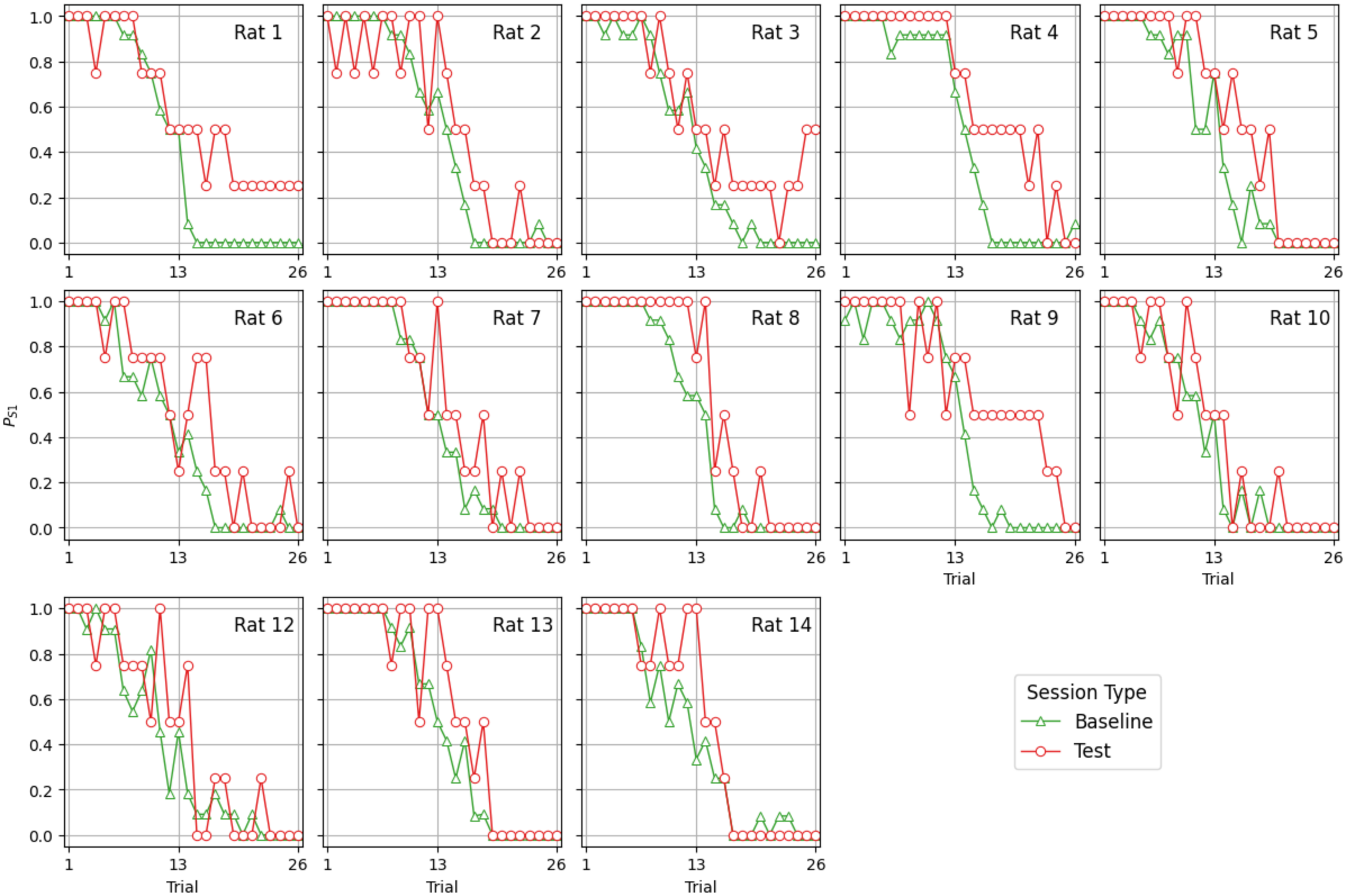
Mean performance for each individual rat in the Long group. Probability of choosing S1 (P_S1_) as a function of trial number during baseline (green triangles) and test (red circles) sessions. The panel displays grouped data from the 4 test and 12 baseline sessions.

**Supplementary figure 2.**
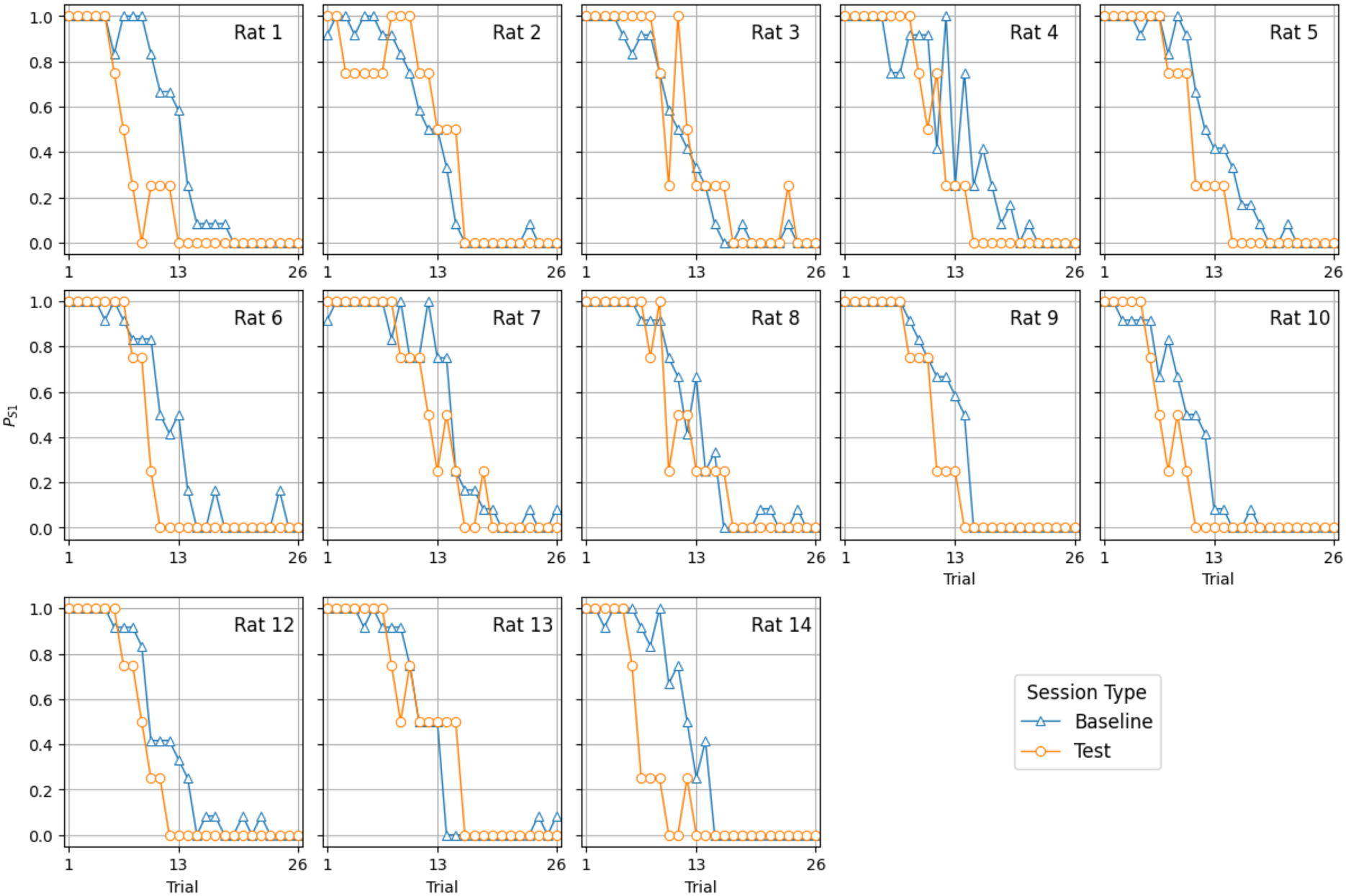
Mean performance for each individual rat in the Short group. Probability of choosing S1 (P_S1_) as a function of trial number during baseline (blue triangles) and test (orange circles) sessions. The panel displays grouped data from the 4 test and 12 baseline sessions.

## Notes

https://www.doi.org/10.5281/zenodo.25100942

### Competing Interest Statement

The authors have declared no competing interest.

